# Sensorimotor beta oscillations during the during the planning and execution of interceptive movements

**DOI:** 10.64898/2026.12.09.772596

**Authors:** Jia-Hao Wu, Liangzhu Zhang, Ethan T Costella, Xuhui Liu, Xiaoxiao Bai, Tarkeshwar Singh

## Abstract

Successful interception of moving targets requires the transformation of visual motion information into appropriately timed motor commands. However, how target motion, especially target speed influences cortical activity during movement preparation and execution remains poorly understood. We recruited 34 participants and examined the effects of target speed on hand kinematics and sensorimotor beta-band oscillations during manual interception. We hypothesized that faster targets would elicit greater pre-movement beta desynchronization, higher peak hand velocity and acceleration, and greater peri-movement beta recovery, with beta recovery positively associated with movement kinematics. Healthy adults intercepted targets moving along a circular trajectory at three angular velocities (75, 105, and 135°/s) while electroencephalographic activity and hand kinematics were recorded. We specified target direction and speed 2 s before targets moved, allowing sufficient time for advance motor preparation. Beta activity over the left sensorimotor region was quantified during pre-movement and peri-movement epochs. Increasing target speed significantly reduced reaction and movement times and increased peak hand velocity and acceleration, although accuracy of movements declined. Contrary to our hypothesis, pre-movement beta desynchronization did not differ significantly across target speeds. However, peri-movement beta recovery increased with target speed (p < 0.001) and was positively associated with peak hand velocity (r = 0.287) and acceleration (r = 0.289; both p = 0.025). These findings suggest that when target-speed information is available sufficiently in advance, greater kinematic demands are not necessarily accompanied by greater preparatory beta desynchronization, whereas peri-movement beta recovery is associated with executed movement kinematics.

**New and noteworthy:** How does target speed influence sensorimotor beta oscillations during manual interception? When target-speed information was provided in advance to participants, they produced faster and more vigorous interceptive movements without significant differences in preparatory beta desynchronization across speeds. However, peri-movement beta recovery increased with target speed and was positively associated with peak hand velocity and acceleration. These findings provide new insights into the relationship between sensorimotor beta oscillations and the preparation and execution of interceptive movements.

## Introduction

Humans routinely intercept moving targets, from catching a ball to grasping a moving object, yet the neural mechanisms underlying these actions remain poorly understood (1–4). Unlike reaching toward stationary targets, interception requires flexible updating of motor plans based on rapidly evolving sensory information about target position and speed. Previous studies suggest that humans use target speed to construct an internal representation of target motion that guides manual interception (5–7). Reliable estimates of target speed are therefore critical for planning and executing interceptive actions.

The middle temporal (MT+) complex of the extrastriate visual cortex plays a key role in motion processing in humans (8, 9) and nonhuman primates (10–12). Its extensive connections with parietal and premotor regions provide a potential neural pathway for transforming visual motion information into motor commands for interceptive actions (8, 11). Although EEG/MEG studies have demonstrated robust motion-related activity in MT+ (13–15), to the best of our knowledge, spectral signatures of target speed have not yet been demonstrated. This is surprising because invasive recordings in nonhuman primates have shown evidence for speed encoding (16, 17).

Here, we explore the possibility that target-speed information may be reflected in sensorimotor beta-band oscillations (13–30 Hz). Since target speed shapes the kinematic demands of interceptive movements (5), sensorimotor beta-band oscillations, which are sensitive to movement kinematics (18), may reflect the transformation of target-speed into appropriate motor commands. Establishing whether target speed modulates these oscillations may therefore provide insights into the predictive and online control of interceptive actions.

Beta oscillations in the sensorimotor cortex decrease in power before and during limb movement, a phenomenon termed movement-related beta decrease (MRBD) or beta event-related desynchronization (ERD). Following movement termination, beta power increases, a phenomenon termed post-movement beta rebound (PMBR) or beta event-related synchronization (ERS) (19, 20). According to the “status quo” hypothesis, beta oscillations facilitate the maintenance of the existing motor state, whereas suppression in beta power is associated with the initiation of new motor plans by releasing those plans from cortical inhibition (21). Thus, if beta desynchronization reflects the preparation of a new motor state, greater kinematic demands imposed by faster-moving targets may be associated with greater pre-movement beta desynchronization.

Conversely, post-movement ERS is thought to reflect the re-establishment of a stable motor state following movement completion. A previous study has demonstrated that the magnitude of beta rebound is sensitive to limb velocity and acceleration (18). Consequently, the higher limb velocities and accelerations associated with intercepting faster-moving targets may elicit greater beta resynchronization. Together, these findings suggest that ERD and ERS may reflect distinct but complementary aspects of sensorimotor control (22), providing a neurophysiological framework for examining the influence of target speed on control of interceptive actions.

Previous research has demonstrated stronger beta-band ERD over contralateral sensorimotor regions during interception of moving targets than during reaching toward stationary targets, suggesting distinct neural control strategies for these actions (23). However, to the best of our knowledge, whether sensorimotor beta dynamics are sensitive to variations in target speed during interception has not been examined. The present study examined whether target speed modulates pre-movement ERD and whether speed-dependent changes in limb kinematics are associated with peri-movement beta recovery. We hypothesized that faster target speeds would elicit greater pre-movement beta desynchronization, higher peak hand velocity and acceleration, and greater peri-movement beta recovery. We further hypothesized that the magnitude of beta recovery would be positively associated with peak hand velocity and acceleration.

## Methods

### Participants

Thirty-four healthy and right-hand adults (18 f, 26.9±3.8 years) were recruited for the study. One participant was excluded from the final analyses because they did not comply with experimenter instructions. All participants provided written informed consent before participation. The study was approved by the Institutional Review Board of The Pennsylvania State University.

### Experimental Apparatus

Participants were seated with their eyes approximately ∼70 cm from the visual display (see Fig. 1A) and performed a visuomotor interception task using a Wacom Intuos Pro digitizing tablet (Wacom Co., Ltd., Saitama, Japan). Visual stimuli and behavioral acquisition were controlled using MATLAB and Psychtoolbox. Binocular eye position was recorded concurrently using a TRACKPixx3 eye-tracking system (VPixx Technologies Inc, Canada). However, the eye-tracking data were not analyzed for this study. Task events were synchronized with the electrophysiological recording using DATAPixx digital output triggers. EEG was recorded using a 64-channel NeurOne™ EEG system (Bittium Inc, Finland). Hand and visual target positions were acquired within the same screen-pixel coordinate system using the Wacom stylus and stimulus presentation functions, respectively. All positions were expressed in a common screen-centered coordinate system, with the fixation cross as the origin (0, 0), and converted to centimeters using pixel-to-centimeter conversion factors derived from the physical dimensions and pixel resolution of the display.

**Figure 1:**
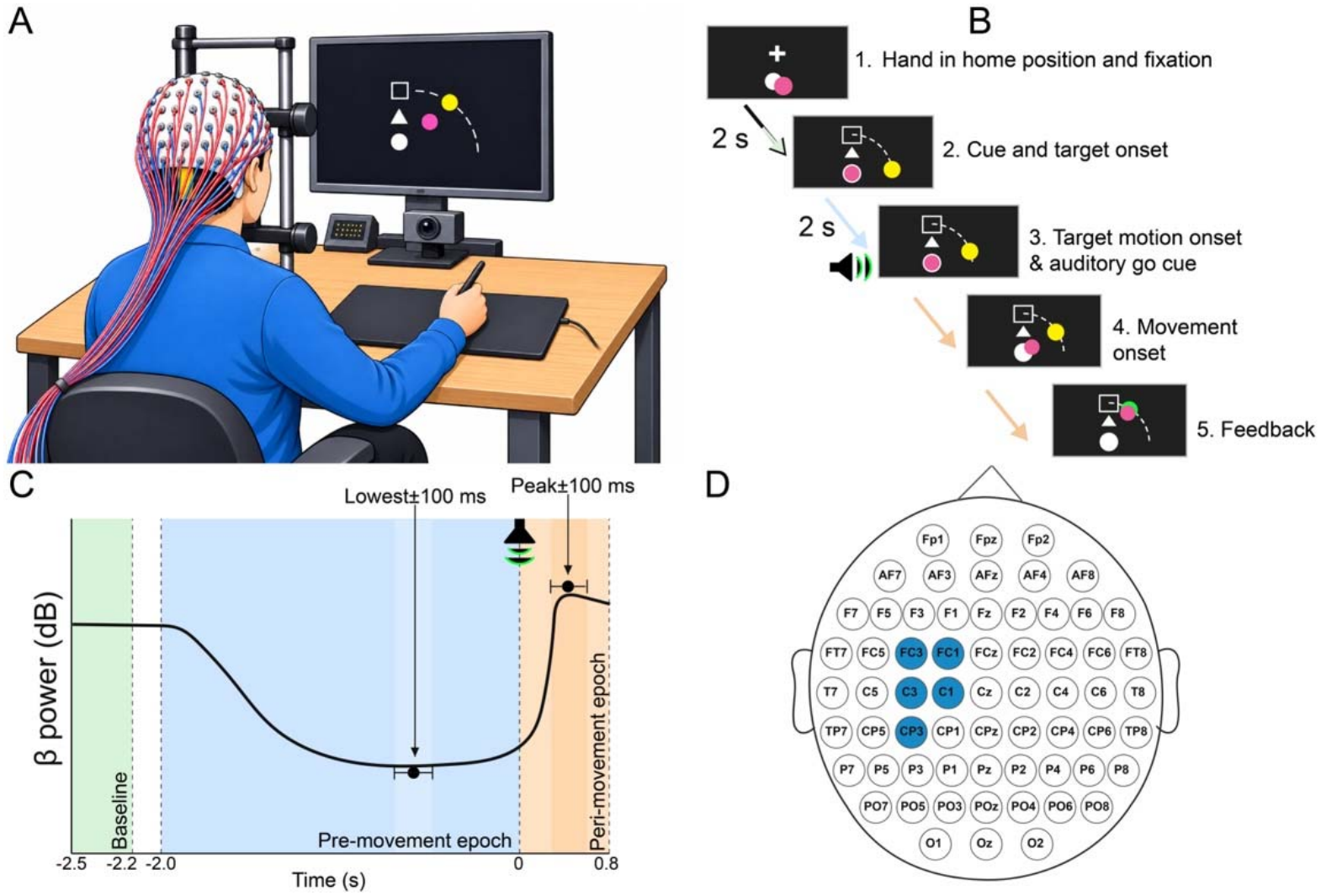
Experimental setup and procedures. A) EEG and other equipment setup. B) Trial flow: Each trial comprised a 2-s fixation period (hand at start position, white circle), followed by a 2-s preparation period with a stationary target (left/right) and speed cue (75, 105, or 135°/s). At auditory go-cue onset, the target moved along a quarter-circular trajectory for interception. Visual feedback was provided after every trial. C) Quantification of pre-movement and peri-movement beta activity. Beta power was expressed in decibels relative to the pre-stimulus baseline (−2.5 to −2.2 s). Pre-movement (−2 to 0 s) and peri-movement (0–0.8 s) beta activity were quantified using unsmoothed power averaged within ±100 ms of the respective trough and peak, identified from smoothed time courses for each participant and speed condition. Pre-movement beta change was referenced to baseline, whereas peri-movement beta change was referenced to the pre-movement trough. All times are relative to auditory go-cue onset (0 s), with target and speed-cue onset at −2 s. D) The region-of-interest (ROI) around the C3 electrode.

### Interception task

Participants performed a seated eye–hand interception task with targets moving along a visible quarter-circular trajectory (radius: 15 cm) in two directions (left/right) at three angular velocities (75, 105, and 135°/s, hereafter referred to as slow, medium, and fast target speeds, respectively), yielding six conditions. Targets started at either the left or right endpoint of the trajectory and moved toward the interception field (white square) at the top center of the screen (see Fig. 1B). The hand start position was 10 cm below central fixation. Each trial began with a 2-s start-position hold, during which participants maintained central fixation. The fixation cross then disappeared and a stationary target and a visual speed cue (one, two, or three arrows indicating slow, medium, or fast target speeds, respectively) appeared and remained visible for 2s.

Participants maintained fixation until target appearance and kept their hand stationary until the auditory go cue (250 ms), at whose onset the target began moving. Participants were instructed to intercept the target before it entered the interception area (square in Fig. 1B). Successful interceptions elicited “Perfect!!” feedback, whereas unsuccessful interceptions elicited “Too slow.” Participants returned to the start position between trials, with randomized intertrial intervals (1–2.5 s). Following 42 practice trials (7 per condition), participants completed nine pseudorandomized blocks of 42 trials (378 total; 63 per condition). Within each block, trials from the six (three speeds x two directions) conditions were presented in a randomized order. Practice trials were excluded from behavioral and EEG analyses.

### EEG acquisition

Continuous electroencephalographic (EEG) activity was recorded from 64 scalp electrodes using a Bittium/NeurOne EEG system at a sampling rate of 1,000 Hz. Electrode positions corresponded to the international 10–20 system. Impedance was maintained below 5 kΩ throughout data collection. Visual-task events were synchronized with the EEG recording using digital triggers generated through the DATAPixx system.

### EEG preprocessing

EEG data were preprocessed in MATLAB 2025a using EEGLAB 2026(24). Continuous EEG data and event markers were imported, bandpass filtered (1–40 Hz), re-referenced to the common average reference. Electrode positions corresponded to the international 64-channel 10–10 system. Independent component analysis (extended infomax) was performed, and ICLabel (25) automatically flagged ocular, muscular, cardiac, line-noise, and channel-noise components with ≥0.80 classification probability. ICA components were visually reviewed, and manually confirmed artifacts were removed before reconstructing the continuous EEG signal.

Cleaned EEG data were epoched from −0.5 to 3.5 s relative to target onset and subsequently time-locked to the auditory go cue for analysis and visualization (target onset: −2 s; go cue: 0 s). Epochs exceeding ±300 μV in any EEG channel were flagged as potential artifacts and removed. When more than 50% of epochs exceeded this threshold, automatic rejection was withheld and the dataset retained for further inspection to avoid excessive trial loss due to persistently noisy channels or residual artifacts.

### Beta-band power estimation

Beta-band activity was defined as 13–30 Hz. Following EEG preprocessing, artifact-cleaned target-locked epochs were band-pass filtered within the beta range using the EEGLAB function pop_eegfiltnew. The analytic signal was obtained using the MATLAB function hilbert, and instantaneous beta power was calculated as the squared magnitude of the analytic signal.

Baseline-normalized beta power was expressed in decibels.

### C3-centered sensorimotor beta analysis

To characterize target-speed effects on sensorimotor beta activity, beta power was averaged across a predefined left sensorimotor region of interest comprising electrodes C3, C1, FC3, FC1, and CP3 (see Fig. 1D) (26). Trials from the two target directions (left and right) were pooled within each target-speed condition, yielding Low-, Medium-, and High-speed beta-power time courses for further analyses.

Pre-movement beta activity was quantified from −2 to 0 s relative to the auditory go cue (Fig. 1C). For each participant and target speed, the beta-power trough was identified from the time course smoothed with an ∼80-ms moving average. Beta power was then averaged over a 200-ms window centered on the trough (±100 ms) using the unsmoothed data. Pre-movement beta change relative to the pre-stimulus baseline was calculated as:

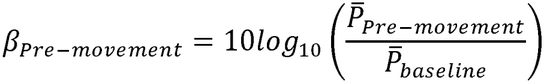

Where *P̄_Pre-movement_* and *P̄_baseline_* represent mean beta power within the trough-centered ±100-ms window and the pre-stimulus baseline (−2.5 to −2.2 s), respectively (18).

Peri-movement beta activity was quantified from 0 to 0.8 s relative to the auditory go cue. For each participant and target speed, the beta-power peak was identified from the time course smoothed with an ∼80-ms moving average. Beta power was then averaged over a 200-ms window centered on the peak (±100 ms) using the unsmoothed data. Peri-movement beta change relative to the participant-specific pre-movement trough was calculated as:

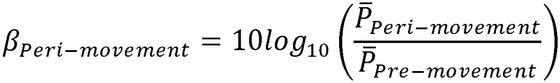

where *P̄_Peri-movement_* and *P̄_Pre-movement_* represent mean beta power within the peri-movement peak-centered and pre-movement trough-centered ±100-ms windows, respectively.

### Hand kinematics

Hand-position data were processed in MATLAB, converted from tablet coordinates to centimeters, and differentiated to obtain trial-wise velocity and acceleration. Peak hand velocity (cm/s) and acceleration (cm/s²) were extracted as measures of movement speed and movement generation rate, respectively. Hand-position data were processed in MATLAB, converted to centimeters, and linearly interpolated where samples were missing. Horizontal and vertical hand velocities were obtained by numerical differentiation of the position time series, and the resultant hand speed was smoothed using a 35-ms moving-average filter. Movement onset was identified within 30–1,500 ms after the auditory go cue as the point at which hand speed exceeded 5 cm/s or 5% of the peak speed within the search interval, whichever was greater. Hand acceleration was obtained by differentiating the hand velocity after 35-ms moving-average filtering, and the resultant acceleration magnitude was filtered again using the same procedure. Peak hand velocity and acceleration were defined as the maximum filtered magnitudes between movement onset and target contact (or trial termination when targets were missed).

Reaction time (RT) and movement time (MT) were calculated from the hand kinematic data for each trial. Movement onset was identified from the smoothed hand-speed trace after the auditory cue. The onset threshold was defined as the greater of 5 cm/s or 5% of the peak hand speed within the post-go search interval and had to be exceeded continuously for at least 40 ms.

Movement onset was searched within 30 ms to 1.5 s following the auditory go cue.RT was defined as the time from auditory go-cue onset to the detected movement onset. MT was defined as the time from movement onset to target contact; when contact time was unavailable, the final valid hand-position sample was used as the movement endpoint.

Peak velocity and acceleration were screened for outliers for each participant and experimental condition using the median absolute deviation (MAD) method, defined as the median of absolute deviations from the sample median. Observations deviating from the median by more than 3 × 1.4826 × MAD were classified as outliers (27). Tukey’s criterion (Q1 − 1.5 × IQR; Q3 + 1.5 × IQR) was applied as a secondary diagnostic check (28), but only trials flagged by the MAD-based criterion were excluded from subsequent analyses. Based on this criterion, one additional participant was excluded from analyses.

### Statistical analysis

Effects of target speed (slow, medium, fast) on C3-centered pre-movement and peri-movement beta activity, peak hand velocity, and peak hand acceleration were assessed separately using one-way repeated-measures ANOVAs, with target speed as the within-participant factor and partial η² as effect size. Significant effects tests were followed by Holm-corrected pairwise comparisons (slow–medium, medium–fast, slow–fast), with α = 0.05. Associations between peri-movement beta activity and peak hand velocity or acceleration were assessed using Pearson correlations after subtracting participant-specific means from both EEG and kinematic measures. Correlation coefficients, exact p values, and 95% confidence intervals are reported.

## Results

### Faster target speeds reduce reaction and movement times, but increase peak hand velocity and acceleration

Representative single-trial hand and target trajectories during interception at slow (left) and fast (right) target speeds (Fig. 2A). Task performance declined with increasing target speed, with mean success rates of 95.1%, 86.6%, and 76.1% for slow, medium, and fast conditions, respectively. Overall success rate was 85.9% (data not shown).

**Figure 2:**
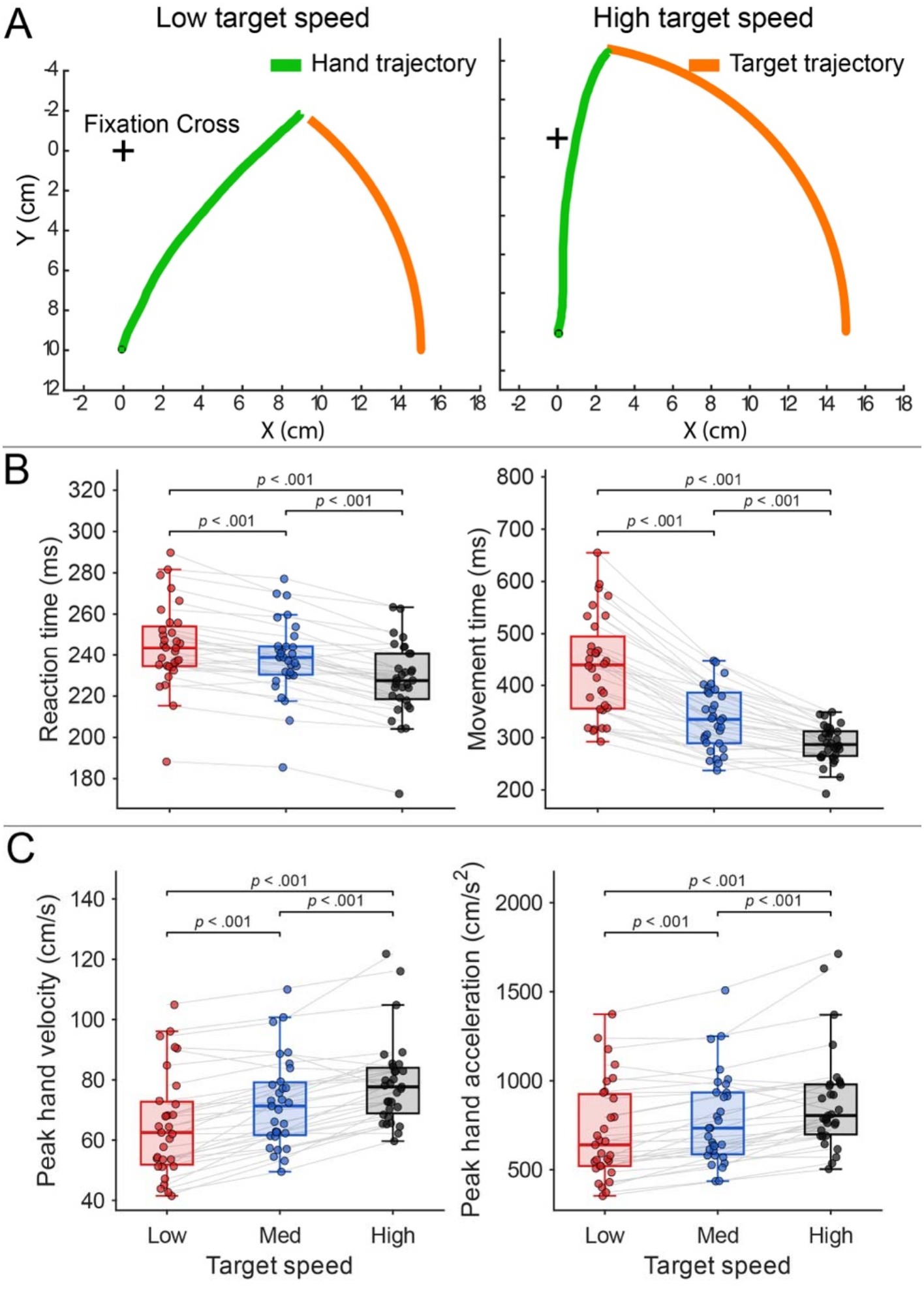
Faster target speeds shorten movement times and increase hand velocity and acceleration. A) A: Representative single-trial spatial trajectories of the hand and moving target for the low and high-speed conditions. B) Reaction time (left) and Movement time (right) both decreased significantly with increasing target speed. C) Peak hand velocity (left) and peak hand acceleration (right) increased significantly with increasing target speeds.

Reaction and movement times (Fig. 2B). Reaction time (RT), movement time (MT), and total completion time decreased significantly with increasing target speed. Mean RTs were 244.80 ± 19.97, 238.53 ± 17.92, and 228.01 ± 18.06 ms for slow, medium, and fast speeds, respectively, with a significant effect of speed, F(2, 62) = 72.13, p < .001, partial η² = .70. Corresponding MTs were 436.10 ± 95.94, 335.55 ± 58.63, and 287.88 ± 35.10 ms, F(2, 62) = 113.39, p < .001, partial η² = .785. Total completion times (RT + MT) were 680.90 ± 102.63, 574.08 ± 61.77, and 515.89 ± 38.60 ms, respectively, F(2, 62) = 121.57, p < .001, partial η² = .797. All pairwise speed comparisons were significant for RT, MT, and total completion time (Holm-adjusted p < .001).

Peak hand velocity and acceleration (Fig. 2C). Both measures increased significantly with target speed. Mean peak velocities were 65.10 ± 17.14, 72.18 ± 14.80, and 79.00 ± 14.32 cm/s for slow, medium, and fast speeds, respectively, F (2, 62) = 46.58, p < .001, partial η² = .61. All pairwise comparisons were significant: medium–slow, t(31) = 6.99; fast–slow, t(31) = 7.13; fast–medium, t(31) = 5.78 (all Holm-adjusted p < .001). Corresponding peak accelerations were 710.92 ± 271.56, 782.21 ± 255.58, and 881.75 ± 281.39 cm/s², F(2, 62) = 39.83, p < .001, partial η² = .57. All pairwise comparisons were significant: medium–slow, t(31) = 5.55; fast–slow, t(31) = 6.83; fast–medium, t(31) = 5.58 (all Holm-adjusted p < .001).

### Target speed modulates peri-movement beta recovery but not pre-movement suppression

Pre-movement beta power was suppressed relative to the pre-stimulus baseline across all target speeds (see Fig. 3A), with mean changes of −1.33, −1.32, and −1.35 dB for slow, medium, and fast conditions, respectively. Target speed had no significant effect on pre-movement beta suppression, F(2, 64) = 0.14, p = .867, partial η² = .004, with no significant Holm-adjusted pairwise differences (see Fig. 3B).

**Figure 3:**
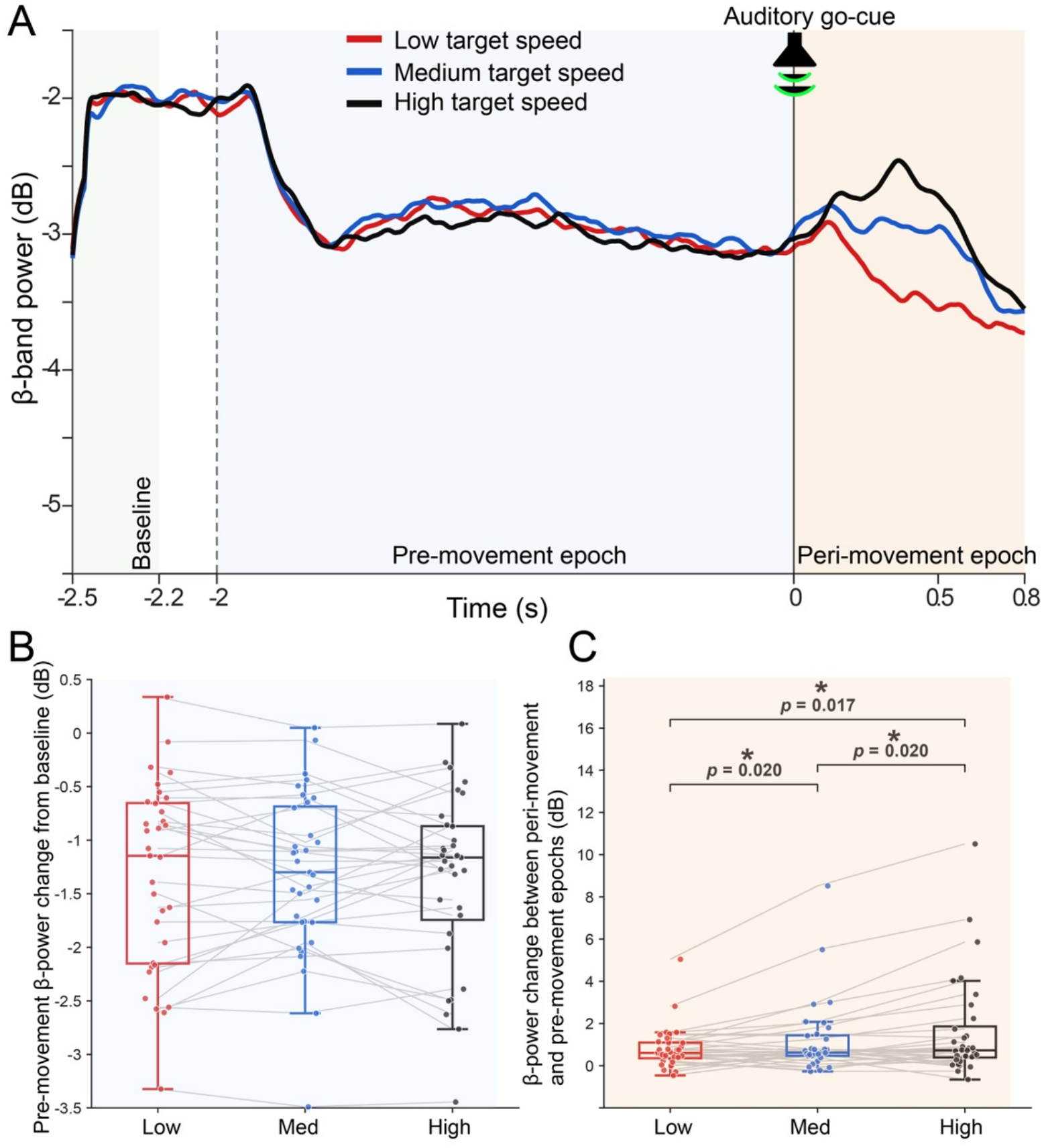
Target speed modulates peri-movement beta recovery but not pre-movement suppression. (A) Beta-power time courses across slow, medium, and fast target speeds. (B) Pre-movement beta suppression relative to baseline did not differ significantly across speeds. (C) Peri-movement beta recovery increased significantly with target speed (p < .001), with significant differences between all speed conditions.

In contrast, peri-movement beta recovery relative to the participant-specific pre-movement trough increased significantly with target speed, F(2, 64) = 8.06, p < .001, partial η² = .201. Mean beta changes were 0.82, 1.21, and 1.62 dB for slow, medium, and fast conditions, respectively (see Fig. 3C). Holm-adjusted comparisons revealed significantly greater recovery for medium versus slow, t(32) = −2.50, p = .020; fast versus medium, t(32) = −2.73, p = .020; and fast versus slow, t(32) = −2.98, p = .017.

Thus, increasing target speed enhanced peri-movement beta recovery without significantly affecting pre-movement beta suppression.

### Peri-movement beta activity correlates positively with peak hand velocity and acceleration

Correlations revealed significant positive associations between central-cluster peri-movement beta activity and peak hand velocity (r = .287, p = .025, 95% CI [.038, .502]; Fig. 4A) and peak hand acceleration (r = .289, p = .025, 95% CI [.038, .506]; Fig. 4B). Thus, greater hand velocity and acceleration were associated with greater peri-movement beta rebound.

**Figure 4:**
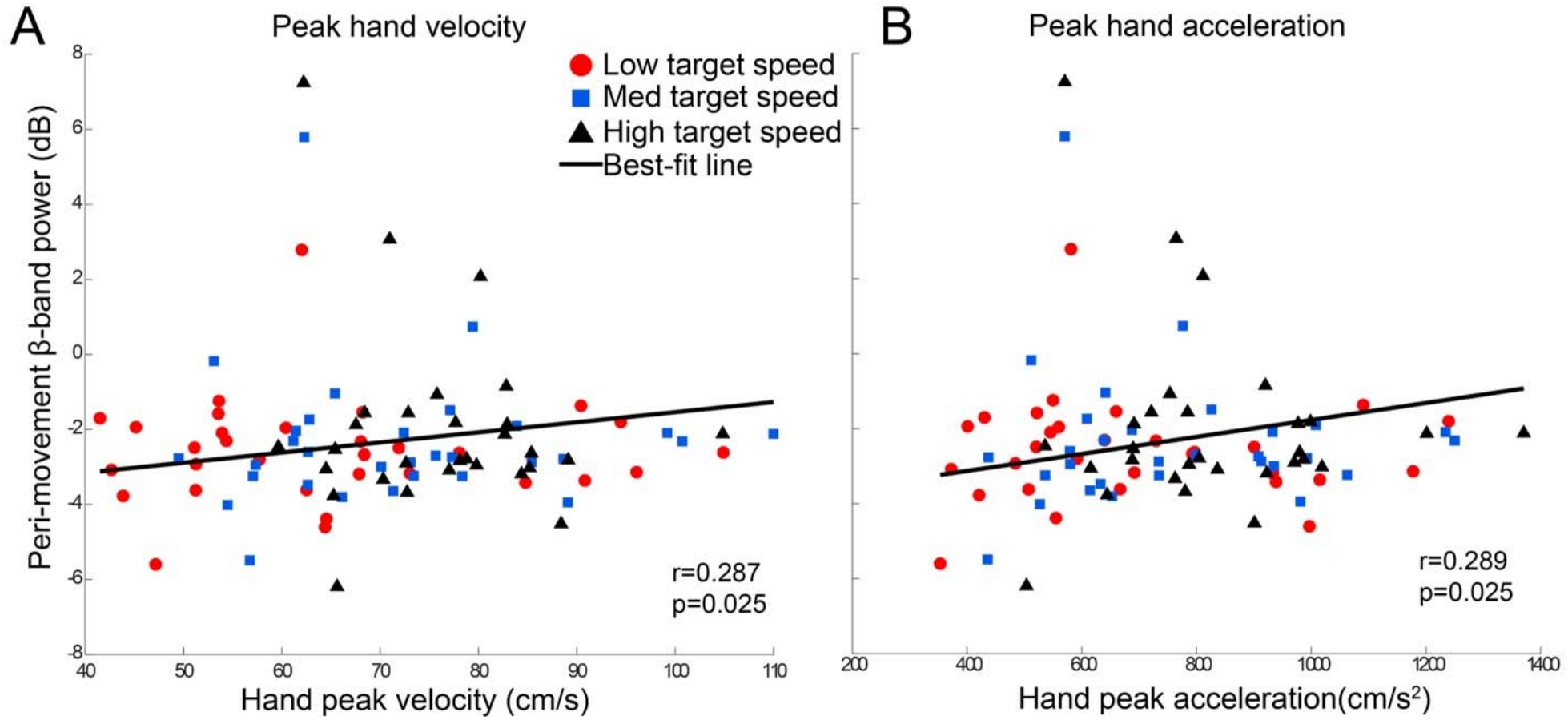
Peri-movement beta activity is positively associated with hand kinematics. Correlations between peri-movement beta activity and (A) peak hand velocity and (B) peak hand acceleration.

## Discussion

The present study examined the influence of target speed on limb movement kinematics and sensorimotor beta-band dynamics during manual interception. Increasing target speed resulted in shorter reaction and movement times, greater peak hand velocity and acceleration, and reduced interception success. Contrary to our hypothesis, pre-movement beta desynchronization did not differ significantly across target speeds, whereas peri-movement beta recovery increased systematically with target speed and was positively associated with peak hand velocity and acceleration.

### Target speed modulates the timing and vigor of interceptive movements

Our behavioral findings are consistent with previous studies demonstrating shorter reaction times (29–33), shorter movement times (32, 34), and higher peak hand velocities (31, 32, 35, 36) when intercepting faster-moving targets. In addition, peak hand acceleration increased systematically with target speed, indicating that participants adjusted not only the speed of their interceptive movements but also the rate at which hand velocity increased. These coordinated adjustments in movement initiation and execution suggest that participants likely increased the vigor of their motor responses (37) to accommodate the greater temporal constraints imposed by faster-moving targets. Nevertheless, interception success declined with increasing target speed, suggesting that these adjustments were insufficient to fully compensate for the increasing task demands.

One potential mechanism underlying these behavioral adjustments is an increase in response urgency with target speed. McCurdy and colleagues recently demonstrated that the speed of a moving target modulates corticospinal excitability during preparation for timed interception (33).

Specifically, faster-moving targets were associated with earlier movement initiation, reduced preparatory suppression, and greater facilitation of corticospinal excitability in the task-relevant muscle. Importantly, the overall increase in corticospinal excitability persisted after accounting for differences in movement onset, suggesting that it was not simply a consequence of earlier movement initiation. The authors proposed that this speed-dependent modulation of corticospinal excitability may reflect heightened response urgency. Within this framework, the shorter reaction and movement times and greater peak hand velocities and accelerations observed in the present study may represent complementary behavioral manifestations of increased response urgency.

Collectively, these findings suggest that target-speed information influences both the timing of movement initiation and the scaling of motor output during interception.

### Pre-movement beta desynchronization is insensitive to target speed

Contrary to our hypothesis, the magnitude of pre-movement beta desynchronization did not differ significantly across target speeds. Previously, Tombini and colleagues demonstrated greater contralateral sensorimotor beta desynchronization during interception of moving targets than during reaching toward stationary targets (23), suggesting a greater involvement of predictive motor control during interception. In our study, however, neither advance knowledge of target speed nor the preparation of motor responses with different kinematics, as evidenced by the differences in peak hand velocity and acceleration (Fig. 2), was accompanied by differential pre-movement beta desynchronization.

Interestingly, in a previous study from our laboratory, we observed greater beta desynchronization at the P3 electrode following the onset of faster-moving targets (38). An important distinction between the two studies is that participants in the earlier study had to estimate target speed from visual motion, whereas participants in the present study were provided with target-speed information a priori. This raises the possibility that speed-dependent beta desynchronization reflects the processing and transformation of visual motion information into motor plans rather than the preparation of movements with different kinematic requirements per se. However, differences in electrode location and the temporal windows used to quantify beta desynchronization preclude a direct comparison between the two studies.

One possible explanation is that preparatory beta desynchronization is more sensitive to uncertainty regarding the upcoming motor response than to its kinematic characteristics (39, 40). In the present study, target direction and speed were specified approximately 2 s before the go cue, allowing participants to prepare their interceptive responses in advance. Consequently, response-selection uncertainty may have been comparable across target speeds despite differences in anticipated movement vigor. Furthermore, Pierrieau and colleagues demonstrated that pre-movement beta activity is better predicted by the estimated action cost than by movement speed alone (41). Thus, the release of inhibition associated with establishing an action-ready sensorimotor state may not scale directly with the anticipated velocity or acceleration of the upcoming movement.

The absence of speed-dependent modulation of preparatory beta activity in the present study contrasts with the greater beta desynchronization observed when target speed had to be estimated from visual motion (38) and the greater corticospinal excitability observed during preparation to intercept faster-moving targets (33). Collectively, these findings raise the possibility that target speed differentially influences the neural processes underlying visual motion processing, sensorimotor transformation, and motor preparation. Specifically, when target-speed information is available a priori, speed-dependent adjustments in motor readiness and the kinematic characteristics of the ensuing movement may not require greater preparatory beta desynchronization.

### Peri-movement beta recovery is sensitive to movement kinematics

Unlike pre-movement beta desynchronization, peri-movement beta recovery increased systematically with target speed and was positively associated with peak hand velocity and acceleration (Figure 4). These findings are consistent with previous observations that movement speed modulates post-movement beta synchronization (18). Similarly, Fry and colleagues demonstrated that post-movement beta rebound was modulated by contraction force and rate of force development (42). Our findings extend these observations to interceptive actions in which movement kinematics emerge in response to external target motion.

Given the proposed involvement of beta oscillations in somatosensory processing and motor control (22), greater beta recovery during interception of faster targets may reflect differences in the processing of movement-related sensory feedback (43). Such processing may be particularly relevant during interception, which involves both predictive and online control (44).

However, our measure of beta recovery was referenced to the pre-movement trough rather than the pre-stimulus baseline and was quantified within 800 ms of the go cue. Because movement completion occurred earlier for faster targets, differences in the timing of beta recovery may also have contributed to the observed speed effect. Furthermore, target speed, movement kinematics, and movement-related sensory feedback covaried in our experiment, precluding identification of their independent contributions. Nevertheless, the positive associations between peri-movement beta recovery and peak hand velocity and acceleration suggest that beta recovery during interception is related to the kinematic characteristics of the executed movement.

## Acknowledgements

We thank Joon Hyun Ko for help with data collection.

## Data Availability

The EEG, gaze, hand-kinematic, and behavioral data supporting this study are publicly available on OpenNeuro under the title “EEG, gaze, and hand kinematics during the planning and execution of interceptive movements” (https://openneuro.org/datasets/ds009152).

